# Decoding the Genetic Architecture of Rhizosphere and Endosphere Microbiome composition in *Lolium perenne*

**DOI:** 10.64898/2026.12.10.772922

**Authors:** Paola Rallo, Abraham L. van Eijnatten, Freddy C. ten Hooven, Jan Kammenga, S. Emilia Hannula, Wim H. van der Putten, Basten L. Snoek, Koen J.F. Verhoeven

## Abstract

Plants can benefit from interacting with their root microbiomes, and harnessing these interactions for improved plant performance requires understanding plant genetic control over microbiome composition. To date, few studies have mapped the genetic controls of bacterial rhizosphere community composition, moreover, insights into the genetic basis of interactions with root endosphere and fungal communities are even more scant. Here we characterized the root-endosphere and rhizosphere microbiome of *Lolium perenne*, an important turf and forage grass species, using 16S and ITS amplicon sequencing in 154 accessions. Using available single nucleotide polymorphisms (SNP) data, we performed a genome-wide association study (GWAS) to identify genetic loci associated with variation in the *L. perenne* root-associated microbiomes. We identified significant SNP-trait associations for relative abundance of individual bacterial and fungal taxa, both in the endosphere and rhizosphere, and for community-level microbiome characteristics such as microbial community composition and diversity. Taxa whose relative abundances were associated with SNP variation included several grass pathogenic genera such as *Drechslera*, *Alternaria* and the putative pathogen *Slopeiomyces*. Importantly, we identified a pleiotropic locus affecting the relative abundance of multiple rhizosphere bacterial genera as well as the overall community composition. This locus harbours a homolog of the *A. thaliana* gene *AtFTIP3*, a regulator of lateral root formation and branching, suggesting that root architectural traits are an important factor in determining overall Lolium microbiomes. We conclude that intraspecific genetic variation in *L. perenne* underlies differences in root-endosphere and rhizosphere microbiomes. Our study identifies several candidate genes that can be followed as potential breeding targets for altered *Lolium*–microbiome interactions.

## Introduction

Soil microorganisms influence plant growth and health by enhancing nutrient uptake (Jacoby et al., 2017), disease resistance (Van Wees et al., 2008), and stress tolerance (Meena et al., 2017). Plant responses to microbes are relevant for crop breeding, since selecting plants with beneficial microbiomes may lead to more productive crops that require fewer plant protection pesticides, thus leading to more sustainable agricultural systems. There is substantial intra-specific variation in plant-microbe interactions (Brown et al., 2020; F. Liu et al., 2019). For instance, root exudates modify rhizosphere microbiome composition, and genotypic intra-species genetic differences in root exudates characteristics can therefore translate into modified microbial communities (Badri & Vivanco, 2009; Carvalhais et al., 2013; Lakshmanan et al., 2012; Lebeis et al., 2015). Identifying the plant genes that govern beneficial or pathogenic plant-microbe interactions could revolutionize plant breeding and biotechnology because of their potential for steering towards growth-promoting plant-microbe interactions in crops.

Genome-wide association studies (GWAS) have recently been used to identify plant genes influencing root microbiome composition. Unlike other genetic approaches such as cross-based QTL analysis (Oyserman et al., 2022), GWAS has the potential to provide high genomic resolution, facilitating the identification of candidate genes for plant trait variation (Beilsmith et al., 2019; Hua et al., 2022). The growing availability of plant genomes and densely genotyped panels of plant accessions has enabled GWAS of root microbiomes in diverse species, including *Arabidopsis thaliana* (Bergelson et al., 2019), *Panicum virgatum* (Singer et al., 2019), *Sorghum bicolor* (Deng et al., 2021), *Setaria italica* (Y. Wang et al., 2022), *Camellia sinensis* (Tan et al., 2022), *Zea mays* (He et al., 2024), *Oryza sativa* (Lin et al., 2025) and *Pisum sativum* (Schneider et al., 2025). These and other studies (Dwivedi et al., 2025; Escudero-Martinez & Bulgarelli, 2023) indicate that plant genes related to a broad range of functions, including plant defence, cell wall integrity, nutrient uptake, metabolites, abiotic stress responses, and immunity shape plant-associated microbial communities.

While rhizosphere community composition is primarily influenced by root exudates and root morphology (Badri & Vivanco, 2009; Carvalhais et al., 2013; Lakshmanan et al., 2012; Lebeis et al., 2015), microbes entering the root endosphere encounter mechanical barriers and are subject to the plant’s immune system (Edwards et al., 2015; Naylor et al., 2017). As a result, the mechanisms by which plants can affect their root microbiomes likely differ between the rhizosphere and endosphere compartments (Tan et al., 2022).

Similarly, initial research indicates that bacterial- and fungal communities are controlled by different genes (Bergelson et al., 2019). Most GWAS studies to date have mapped bacterial rhizosphere communities, with the endosphere and fungal communities being understudied. Comprehensive studies that map root endosphere and rhizosphere microbiomes including both bacteria and fungi will help to determine whether the same or distinct host loci control these compartments and kingdoms.

Here, we investigated host-genetic effects on bacterial and fungal microbiome composition in the root endosphere and rhizosphere of *Lolium perenne*, a widely cultivated turf and forage grass. This grass species hosts distinct bacterial and fungal communities in its root endosphere and rhizosphere that are partly shaped by plant genotype (Kukla et al., 2014; Paina et al., 2024; Tannenbaum et al., 2020, 2021). It is frequently grown as a monoculture (Boller et al., 2010), where plant-microbe interactions are especially important for nutrient acquisition, disease suppression, and stress tolerance (Sanguin et al., 2009; Shipton, 1977). Using 16S and ITS amplicon sequencing of rhizosphere and endosphere microbiomes from a panel of 154 *L. perenne* accessions, we performed GWAS using dense SNP data to map the genetic underpinnings of root microbiome variation. We aimed to identify plant genes that are associated with variation in *L. perenne* microbiomes, to gain insight in the functions and pathways that control microbiome composition in this species. We further tested the hypotheses that plant genetic control over microbiome composition is different in the endosphere than in the rhizosphere.

## Material and methods

### Plant material and SNP map

From a population of diploid perennial ryegrass (*Lolium perenne L.)* accessions that were previously resequenced and for which dense genotyping information is available (Fois et al., 2021) we included 154 accessions in our study. The 154 plants were maintained prior to our study in a common garden field plot at the DLF Research Center, 4660 Store Heddinge, Denmark (**Figure 1**). We collected cuttings from these plants and grew them individually in pots at the Netherlands Institute of Ecology (NIOO-KNAW, Wageningen, The Netherlands) greenhouse for six months prior to the common garden experiment (see below). To make the SNP map we downloaded the VCF file provided by Fois et al., 2021 (based on the genome assembly by Byrne et al. (2015)), filtered the SNPs on quality > 200 and allele count > 2, recoded the genotypes such that REF = 1, HET = 2, ALT = 3, MISSING = 9, and saved the resulting SNP map with 14,288,946 single nucleotide polymorphisms (SNPs) across seven chromosomes as an R object.

**Figure 1.**
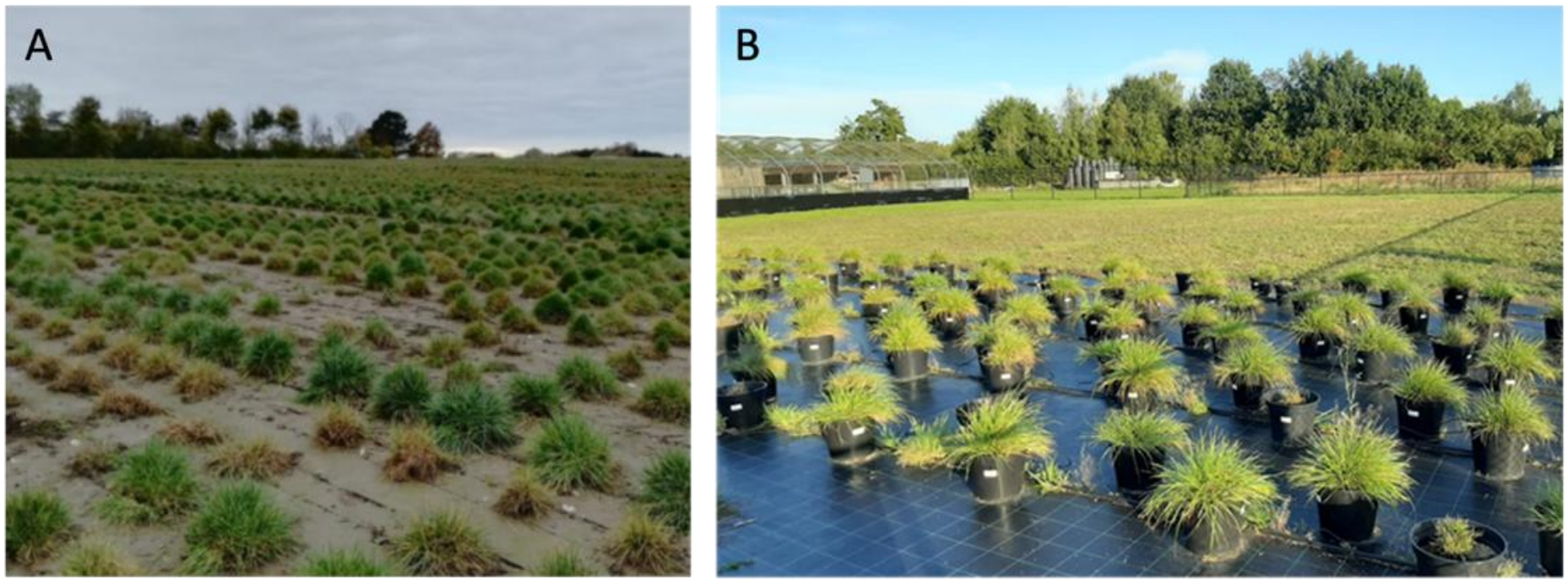
(**A**) *Lolium perenne* accessions growing in the field in Denmark (**B**) Experimental garden experiment located at The Netherlands Institute of Ecology.

### Common garden experiment

A common garden experiment was conducted in the experimental garden at the Netherlands Institute of Ecology (**Figure 1**), in which we exposed a single replicate of each of the 154 *L. perenne* accessions to the same soil and let them grow for five months. Plant accessions were grown as individual plants in 10L pots using a mixture of 90% commercial river sand and 10% sandy soil collected from three grassland fields (N52° 01.718’ E5° 47.928’, N52° 00.893’ E5° 47.241’, N52° 04.312’ E5° 44.168’). The soil from the three grassland fields was mixed prior to the experiment and was added as an inoculum to each pot to provide the same diverse, natural soil microbiome to all plants at the start of the experiment. In addition, we collected 35g of soil from each pot in which these plants were growing before the start of the experiment, which was homogenized and mixed with the grassland inoculum. The experiment followed a constant water regime through an automatic drip irrigation system, which ensured sufficient water supply and absence of drought stress, and 5.6 g of slow-release nutrients (Osmocote Extract Mini 3-4) were added to each pot to avoid nutrient deficit. Weeds were removed periodically from the experimental pots.

After five months, we harvested a quarter of each plant’s root system from which we collected the soil attached to the roots (rhizosphere) and root samples for endosphere analysis. Rhizosphere samples were collected by manually shaking roots to remove excess sand and then collecting the sand attached to the roots. Samples were kept on dry ice and then stored at −80 °C until further processing. To sample roots for endosphere analysis we used the protocol described by Hannula et al. (2019). Specifically, plant roots were placed on a wire screen with 350 µm mesh size and gently washed with water to remove soil aggregates attached to the root surface. We then sampled fine-roots using sterile forceps and then transferred them to a 15 ml falcon tube filled with 10 ml autoclaved Dulbecco’s phosphate-buffered saline (DPBS, Sigma-Aldrich, Darmstadt, Germany). The root samples were then sonicated in a BRANSONIC ultrasonic cleaner for 10 min (ten 30s bursts followed by ten 30s rests). After sonication, the roots were rinsed with demi-water three times and then stored at -80 °C until processing.

### Isolation of microbial DNA and amplicon sequencing

DNA was isolated from 0.25 g of sand (rhizosphere) and 0.3 g of roots (endosphere) using the Power Soil DNA extraction kit (Qiagen, Hilden, Germany) according to the manufacturer’s instructions. The DNA concentration and purity were measured via a Nanodrop spectrophotometer (Thermo Scientific, Hudson, NH, USA). Library preparation and sequencing were performed at McGill University and the Génome Québec Innovation Centre (Canada). To target the V4 region of the bacterial 16S the primers 515FB and 806RB were used (Apprill et al., 2015; Caporaso et al., 2011; Parada et al., 2016) while for fungi the primers ITS4ngs and ITS3mix targeting the ITS2 region were used (Tedersoo et al., 2015). Libraries were sequenced using the Illumina MiSeq 300PE platform.

### Programming language and packages

All analysis was done in the R programming language (v.4.6.0) (R Core Team, 2022) and figures were made using the ggplot2 package (v.4.0.4) (Martin et al., 2022) and the cowplot package (v.1.2.0.) (Claus O. Wilke, 2025).

### Microbiome characterization

Bacterial sequences were analysed using DADA2 (v. 1.12) (Callahan et al., 2016) using SILVA (v.132) (Quast et al., 2012) as reference database and fungal sequences were processed with PIPITS (v. 2.3) (Gweon et al., 2015) using the UNITE database (v. 8.0) (Abarenkov et al., 2010) as reference database. All reads not from bacterial or fungal origin (i.e., plant material, mitochondria, chloroplasts) were removed from the datasets. Fungal samples with less than 1000 reads were discarded; the average read depth for the remaining 105 samples in endosphere and 151 samples in rhizosphere was respectively 7,254 and 15,137 reads. Bacterial samples with less than 1000 reads were also excluded from further analysis; the average read depth for the remaining 151 samples in endosphere and 147 samples in rhizosphere was respectively 11,660 and 18,494 reads.

### Mantel tests

Pairwise genetic correlations between genotypes were calculated based on all SNPs. Genetic distances between genotypes were then calculated as 1 – genetic correlations. Pairwise microbiome distances between samples were calculated using Bray-curtis dissimilarity. Mantel tests were performed to determine the correlation between host genetic distances and rhizosphere and endosphere microbiome distances using the mantel() function in the R package vegan (Oksanen et al., 2012), with 9999 permutations and using Spearman correlations to reduce the impact of outliers.

### Traits used in GWAS

We characterized the microbiomes of each individual accession in three different ways. First, the relative abundance of individual microbial taxa was calculated using total sum scaling (TSS) and aggregated to the genus rank. We excluded from further analysis all taxa with a mean relative abundance < 0.01. Second, using these relative abundances we performed PCoA analysis (separately for endosphere and rhizosphere) based on the pairwise Bray-Curtis distances between microbiomes and extracted projections on PCoA1, PCoA2 and PCoA3 as quantitative descriptors of microbiome community composition. Third, we calculated the Shannon diversity index as a measure of the alpha diversity of the microbiomes.

### Genome-wide association study

We used the lme4qtl R package to perform GWAS (Ziyatdinov et al., 2018). For each SNP, we model microbiome descriptors (specifically, the relative abundance of individual microbial genera, the PCoA axis scores, and Shannon index; see above) using a mixed linear model with population structure as a random effect and the SNP genotype as a fixed effect. We used the covariance matrix between the *L. perenne* accessions based on the SNP data as kinship matrix in the GWAS model to correct for population structure. For the genus relative abundance phenotypes, we only mapped genera that occurred in > 30% of the samples with GWAS. For GWAS using the Shannon index as a phenotype we included the samples’ read depth as cofactor in the model, because read depth can create bias in diversity estimates.

For GWAS on relative abundance phenotypes we only used SNPs with a minor allele frequency (MAF) > 0.1. For GWAS on Shannon/PCoA phenotypes, for which all genotypes have non-zero values, we used a MAF of 0.05 (Kido et al., 2018). We determined significance of SNP-phenotype associations using a Bonferroni threshold based on a nominal alpha of 0.1, which corresponds to a threshold of -log10(P) = 7.47 for rhizosphere phenotypes and 7.49 for endosphere phenotypes. After observing that several different phenotypes associated with the same genomic region, we evaluated all traits mapping to this pleiotropic locus with 6 <-log10(P) < Bonferroni threshold also with a more relaxed FDR-based significance threshold of 0.1 (Benjamini & Hochberg, 1995), in order to reduce potential type II errors at this specific locus.

### Gene annotation

To determine candidate genes affecting microbial phenotypes in *L. perenne* microbiomes, we evaluated the genes around peak SNPs. To obtain gene annotations, we downloaded and read in the genome assembly (Byrne et al., 2015) using the *readDNAStringSet* function from the Biostrings package (Pagès et al., 2017). From all sequences predicted “gene” and “ncRNA” in the corresponding gff (70534 genes and 10287 non-coding RNAs), we extracted the sequences from the genome assembly and stored them in a fasta file using the write.fasta() function from the seqinr package (Charif & Lobry, 2007). To identify homologs, we blasted the sequences using blastx (nucleotide to protein blast) (Altschul et al., 1990) against the *Arabidopsis* TAIR10 proteome with an E-value cutoff of 0.00001. For each gene/ncRNA we chose the top 10 homologous gene sequences based on the bitscore. Blast outputs for each sequence match an NCBI database accession number. Using the *entrez_fetch(rettype = “txt”)* function from the rentrez package (Winter, 2017), we scraped all the raw text in the html from the NCBI database page corresponding to the accession numbers of the homologous sequences to get TAIR gene names. For each peak SNP we focused on an interval of 0.1 Mbp on both sides (0.2 Mbp in total) when assessing candidate genes.

## Results

### Microbiome structure and diversity in rhizosphere and root endosphere

We used a population of 154 recently sequenced perennial ryegrass (*Lolium perenne L*.) genotypes (Fois et al., 2021) and measured the microbiome using 16S (**File S1**) and ITS (**File S2**) amplicon sequencing. For the bacterial community, PCoA analysis showed that PCoA1 (explaining 88.8% of variation in bacterial community structure) strongly separated endosphere from rhizosphere communities (R^2^ = 0.44; *p* < 0.001; **Figure 2A**). Shannon diversity was higher in the rhizosphere than in the endosphere (**Figure 2B**). The endosphere bacterial community was dominated by the classes Alphaproteobacteria, Deltaproteobacteria, Gammaproteobacteria, Actinobacteria, Anaerolineae, and Bacteroidia (**Figure 2C**). The most abundant genera in the endosphere were unknown *Burkholderiaceae* (9.3%), *Ohtaekwangia* (7.0%), unknown *A4b* (family in class Anaerolineae; 6.9%), *Haliangium* (5.7%), *Caldimonas* (4.7%) and *Streptomyces* (4.0%). The rhizosphere showed a larger variety of classes and a larger proportion (as compared to endosphere) of amongst others Planctomycetacia. The most abundant taxa with genus-rank annotations were *Gemmata* (1.7%), *Pirellula* (1.3%), *Polycyclovorans* (1.0%), *Gaiella* (0.8%) and *Deviosa* (0.8%).

**Figure 2.**
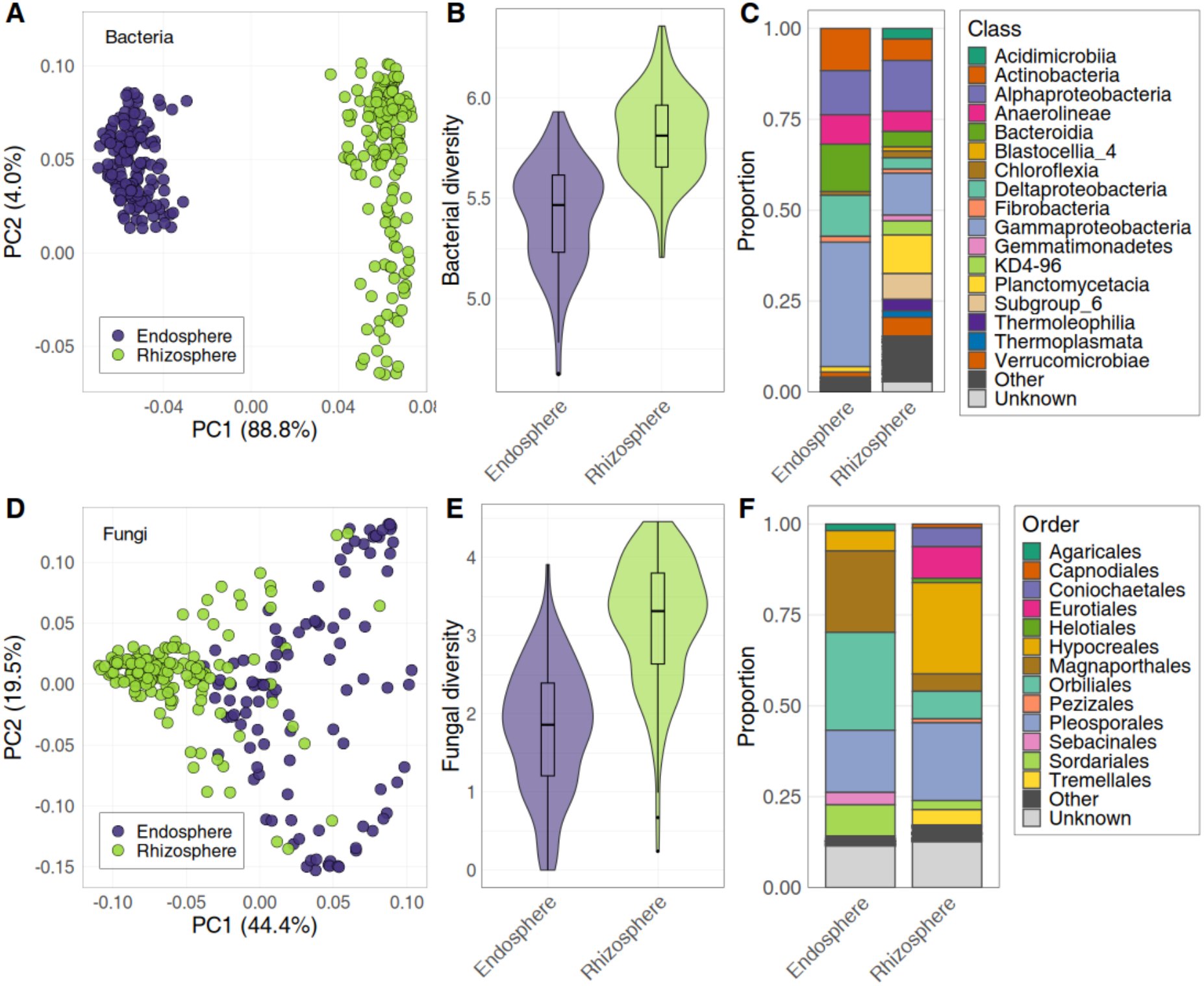
(**A**) PCoA of bacterial community composition (genus rank) using Bray-Curtis distance. (**B**) Alpha diversity of the bacterial community expressed using Shannon index. (**C**) Bacterial composition at class rank (**D**) PCoA of bacterial community composition (genus rank) using Bray-Curtis distance. (**E**) Alpha diversity of the fungal community expressed using Shannon index. (**F**) Fungal composition at order rank.

For the fungal community, PCoA showed that PCoA1 (explaining 44.4% of variation fungal community structure) separated the endosphere from the rhizosphere samples (R^2^ = 0.15; *p* < 0.001; **Figure 2D**), although with some overlap. The Shannon diversity of fungal communities was higher in the rhizosphere than in the endosphere (**Figure 2E**). The fungal endosphere community was dominated by the orders Magnaporthales, Orbiliales, and Pleosporales (**Figure 2F**). Especially unknown *Orbiliaceae* (26.4%) and the genus *Slopeiomyces* (22.0%) made up a large proportion of the fungal endosphere community. Interestingly, *Slopeiomyces* is a putative grass pathogen based on its close relatedness to *Gaeumannomyces tritici*, the causal agent of take-all disease in wheat, and to *Ilyonectria macrodidyma*, a causal agent of root rot (Cotton et al., 2019; Heinen et al., 2020; Hernández-Restrepo et al., 2016; Klaubauf et al., 2014; Vitale et al., 2012). We also noticed other potentially pathogenic genera with high relative abundance in the endosphere, including *Alternaria* (4.7%) and *Drechslera* (1.8%). In the rhizosphere, we observed higher order rank diversity and larger proportions of amongst others Hypocreales and Eurotiales. The genera with the highest relative abundance in the rhizosphere were *Alternaria* (7.6%), *Penicillium* (7.5%) and *Slopeiomyces* (4.8%).

### Plant population structure and correlation with microbiome variation

The population of 154 *L. perenne* accessions harboured 14,288,946 SNPs across seven chromosomes with an average of one SNP every 171 bp. We compared plant genetic backgrounds and potential population structuring by calculating correlations between the accessions’ SNP profiles and performing hierarchical clustering on the resulting correlation matrix. We observed only weak grouping in our *L. perenne* population based on the SNP profile correlations between accessions (Range: 0.02 to 0.48; Q95: 0.13) (**Figure S1**), indicating the absence of a strong population structure. Using independent Mantel tests (9,999 permutations), we found no correlation between host genetic distance and either bacterial or fungal community dissimilarities in the rhizosphere or endosphere, consistent with the absence of strong genetic population structure. Because strong population structure can cause false positive SNP-trait results in GWAS analysis (Marchini et al., 2004), the absence of an overall genotype–microbiome correlation facilitates searching for associations between specific genetic variants and particular components of the microbiome by means of GWAS.

### Genome-wide analysis of SNP-microbiome associations

Next, we performed GWAS to associate host genetic variation with microbiome variation at three different levels: 1) relative abundances of the individual bacterial and fungal genera, 2) alpha diversity (Shannon index), and 3) community composition (three PCoA axes scores per kingdom/compartment) (**File S3**). We included genera present in >30% of samples, amounting to 8 fungal genera from the root endosphere, 51 fungal genera from the rhizosphere, 58 bacterial genera from the endosphere, and 125 bacterial genera from the rhizosphere. We determined significance using a Bonferroni threshold (α = 0.1, -log10(P) ≈ 7.5), yielding Quantitative Trait Loci (QTLs) for 70 total genera (16 endosphere bacteria, 29 rhizosphere bacteria, 3 endosphere fungi, and 22 rhizosphere fungi (**Table 1**, **Figure 3, File S4**). We noticed that four rhizosphere bacterial genera together with PCoA1 mapped to the same locus (chr 7, 290.46 Mbp). We also found QTLs for the bacterial and fungal Shannon diversity of the rhizosphere and the microbiome composition in the endosphere and rhizosphere of bacteria and fungi. When relaxing the strict Bonferroni threshold to -log10(P) = 7 we found minor QTLs for an additional 57 microbiome phenotypes (**Table 1, File S4**). To determine potential candidate genes we blasted all genes and non-coding RNAs in the *Lolium perenne* genome to the *A. thaliana* proteome (**File S5**) and collected the genes and their *A. thaliana* homologs in a 0.2 Mbp interval around each peak SNP (**File S4**).

**Figure 3.**
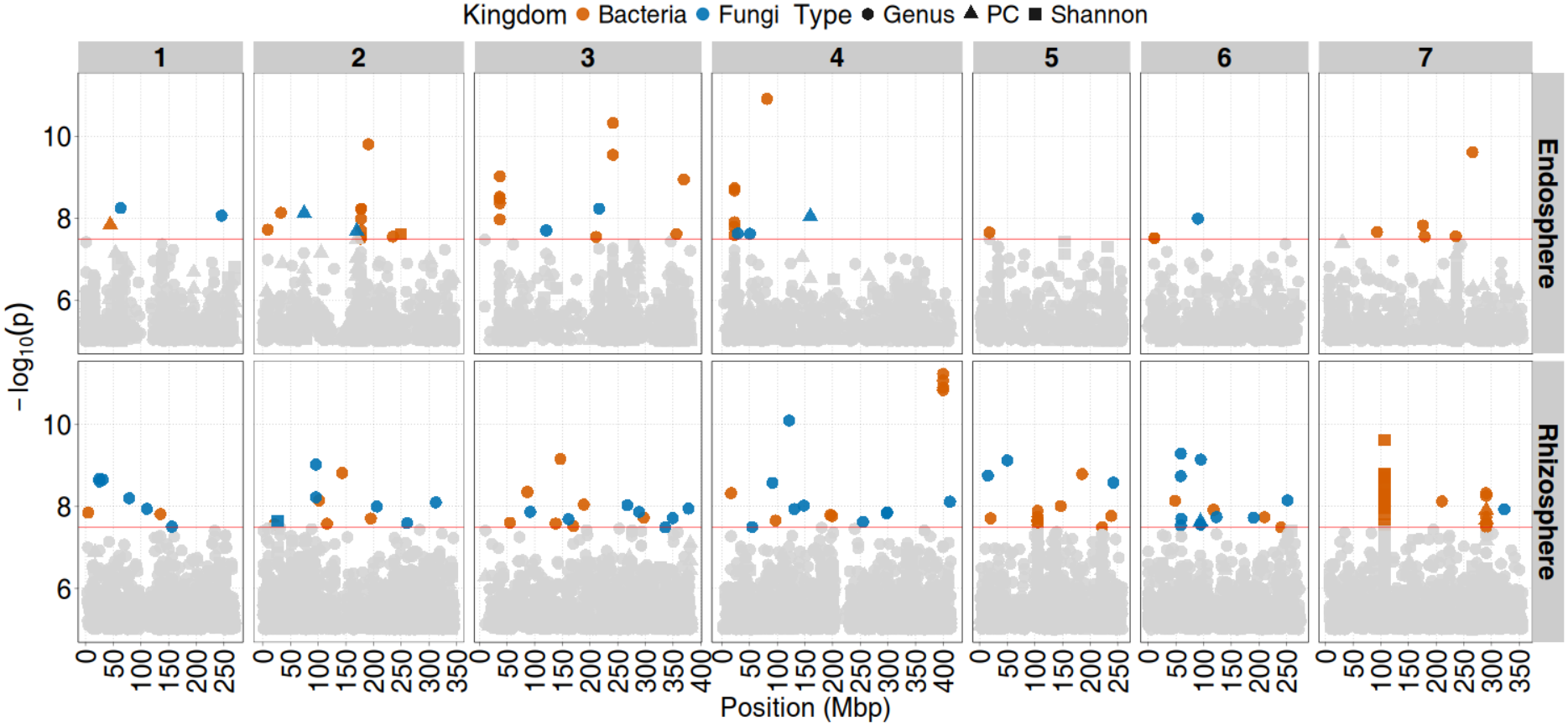
Manhattan plot showing the combined GWAS results of all phenotypes. Top panel shows the endosphere results and the bottom panel the rhizosphere results. X-axis shows the SNP position and the y-axis shows the -log10(P-value). The shape of each point indicates the type of phenotype (genus relative abundance, principal component, or Shannon diversity) while the color indicates if the phenotype is of bacterial (orange) or fungal (blue) origin. The orange line indicates the Bonferroni significance threshold at 0.1.

**Table 1.**
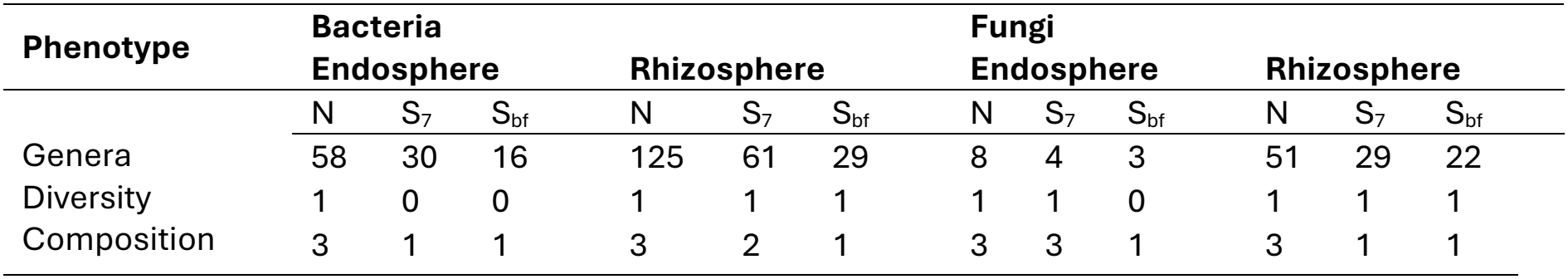
Number of microbiome descriptors (relative abundance of individual genera, diversity index, and compositional index) with significant plant SNP associations in endosphere and rhizosphere compartments. N refers to the total number of phenotypes used in the analysis whereas S indicates the number of significant phenotypes (S_bf_: Bonferroni significance threshold at alpha=0.1; S_7_: significance threshold at -log(10)=7).

| **Phenotype** | **Bacteria** |  |  |  |  |  | **Fungi** |  |  |  |  |  |
|  | **Endosphere** |  |  | **Rhizosphere** |  |  | **Endosphere** |  |  | **Rhizosphere** |  |  |
|  | N | S<sub>7</sub> | S<sub>bf</sub> | N | S<sub>7</sub> | S<sub>bf</sub> | N | S<sub>7</sub> | S<sub>bf</sub> | N | S<sub>7</sub> | S<sub>bf</sub> |
|---|---|---|---|---|---|---|---|---|---|---|---|---|
| Genera | 58 | 30 | 16 | 125 | 61 | 29 | 8 | 4 | 3 | 51 | 29 | 22 |
| Diversity | 1 | 0 | 0 | 1 | 1 | 1 | 1 | 1 | 0 | 1 | 1 | 1 |
| Composition | 3 | 1 | 1 | 3 | 2 | 1 | 3 | 3 | 1 | 3 | 1 | 1 |

The pleiotropic locus on chromosome 7 (∼290.46 Mbp) stood out as this locus was found to be associated with multiple different aspects of variation in microbiomes: PCoA1 of the bacterial rhizosphere community and relative abundance of the genera *Acidothermus*, *Gaiella*, *mle1-7* (family *Nitrosomonadaceae*), and *Tumebacillus* (**Figure 4**). Using Benjamini-Hochberg FDR correction instead of the strict Bonferroni threshold revealed additional associations between this pleiotropic locus and the Shannon diversity as well as the genus *RB41* (family *Pyrinomonadaceae*) (adjusted P < 0.1) (**File S6**). Furthermore, we noticed close-to-significant associations with the same peak SNP for the genera *Pseudolabrys* (-log10(P) = 5.9 and *Pseudonocardia* (-log10(P) = 7.4). The peak-SNP genotype at this pleiotropic locus corresponds roughly to two clusters visible in the PCoA, suggesting that this locus partitions two distinct rhizosphere communities (**Figure S2**). We investigated potential candidate genes and found four genes in a 0.2 Mbp interval around the peak SNP that were homologs of the *A. thaliana* genes *AtFTIP1*, *AtFTIP3*, *AtNAMT1*, and *AtTBCC1* (**Figure 4**). *AtFTIP3* (also known as *AtMCTP3*) has been shown to be a master-switch triggering lateral root formation and branching by interacting with auxin response factors (Xuan et al., 2024), making it a particularly plausible candidate for affecting the rhizosphere microbiome via changes in root architecture or exudation patterns.

**Figure 4.**
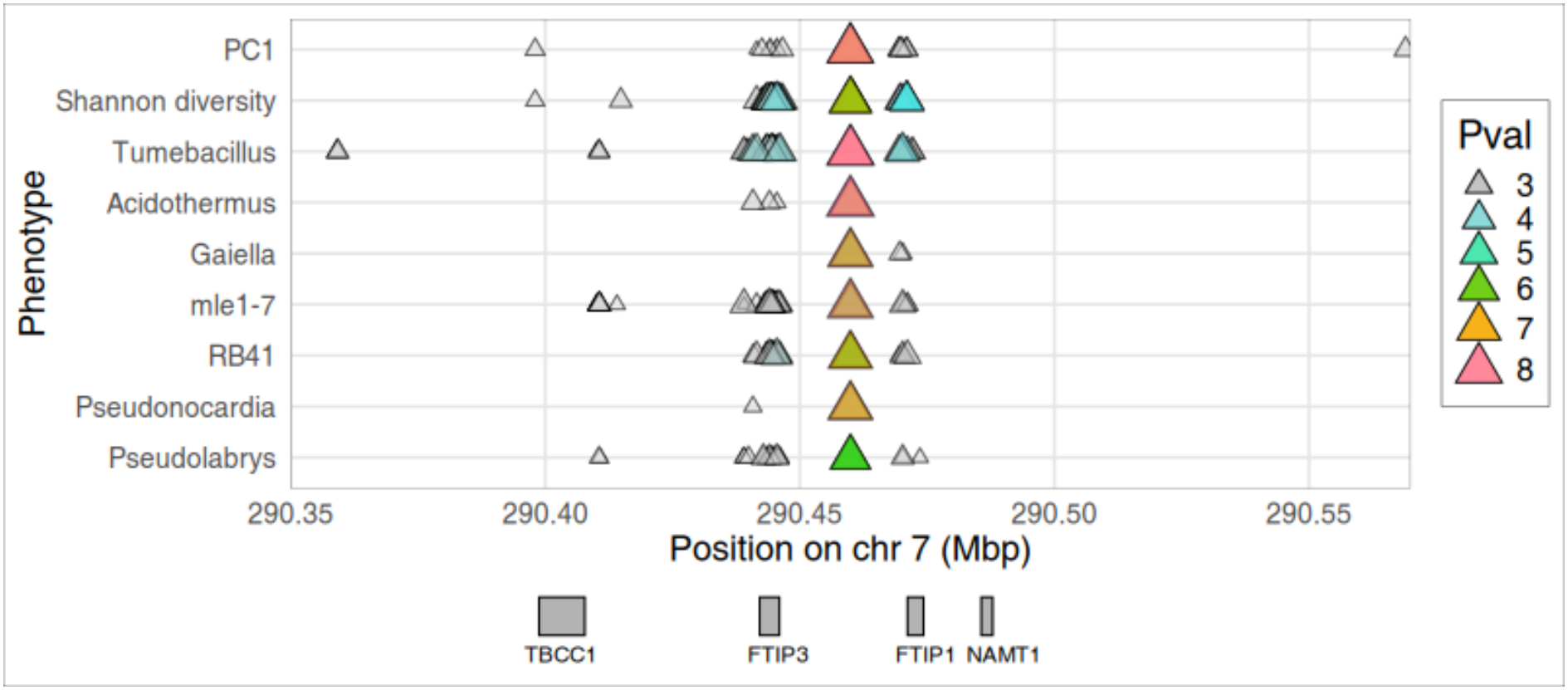
QTLs at the identified pleiotropic locus. Y-axis shows different microbiome characteristics used as traits in GWAS while the x-axis shows the SNP position on chromosome 7. Every triangle corresponds to a SNP with -log10(P) > 3. The color and size correspond to the SNP p-value. At the bottom, the grey boxes indicate the *L. perenne* genes present in this interval and the text below indicates their closest *A. thaliana* homolog.

Next to the pleiotropic locus we discovered candidate genes affecting individual aspects of rhizosphere or endosphere microbiome variation (**File S4**) of which we highlight some of the most relevant in Table 2. Several of these candidate genes were detected near GWAS peaks for the relative abundance of specific bacterial, fungal or protist genera with known plant pathogenic (*Alternaria*, *Drechslera,* putatively *Slopeiomyces*) or growth promoting (*Mesorhizobium*) properties (see discussion).

**Table 2.** Selection of candidate genes identified in microbiome GWAS analysis. Candidate genes (with Arabidopsis homologs) are within 0.1 Mbp from QTL peak positions.

| QTL peak position (bp) | -log10(p) | Component | Genus affected | Candidate gene homolog | Candidate gene function |
|---|---|---|---|---|---|
| 58807906 | 9.3 | rhizosphere | *Alternaria* | *AtOTU2* | Protist pathogen resistance (Li et al. 2025) |
| 297373429 | 7.8 | rhizosphere | *Slopeiomyces* | *AtALA1* | Root exudation and fungal pathogen resistance (Wang et al. 2025) |
| 177589671 | 8.2 | endosphere | *Pir4 lineage* | *AtSTP3* | Sugar symporter, interaction with endphytic bacteria (Chen et al. 2023) |
| 93083912 | 7.7 | endosphere | *Mesorhizobium* | *AtSVL1* | Cellulose deposition, cell wall integrity, and root hair formation (Hayashi et al., 2008; Yeats & Somerville, 2016) |
| 265681851 | 9.6 | endosphere | *Niastella* | *AtACO1* | Ethylene production in root tips and lateral root development (C. H. Park, 2018) |
| 216314473 | 8.2 | endosphere | *Drechslera* | *AtPME11* | Pectin methylesterase activity( (Lagrèze et al., 2025; Pecatelli et al., 2026) |

## Discussion

Plants have substantial genetic control over their root microbiomes, as has been shown through GWAS studies in *Arabidopsis thaliana*, tomato, rice, and other plants (Deng et al., 2021; He et al., 2024; Lin et al., 2025; Schneider et al., 2025; Singer et al., 2019; Tan et al., 2022; Y. Wang et al., 2022). Here, we extend this existing body of work by revealing the genetics underlying bacterial and fungal root endosphere and rhizosphere microbiome variation in a population of the important turf and forage crop *Lolium perenne*. Consistent with previous studies (Bergelson et al., 2019; Deng et al., 2021; Edwards et al., 2015; Horton et al., 2014) our GWAS results identified plant candidate genes related to functions such as root development, plant defenses, cell wall integrity and nutrient metabolism. However, we found different loci associated with endosphere versus rhizosphere communities, and with fungal versus bacterial communities. That finding indicates separate mechanisms controlling these communities. Also at the taxon level, we found mostly non-overlapping associations, suggesting that host mechanisms independently control individual microbial taxa. Despite such taxon-specific mechanisms, we also identified a single pleiotropic locus, influencing rhizosphere bacterial community composition, diversity, and the relative abundance of several different genera. This pleiotropic locus mapped to an *FTIP3* gene homolog suggesting that plant genetic variation in lateral root formation is an important determinant of rhizosphere microbiomes.

So far, endosphere microbiomes have been underrepresented in genetic studies, with the majority focusing on the rhizosphere microbiome. Nevertheless, the study of root endosphere microbiomes is important because it represents a crucial habitat for plant growth promoting bacteria involved in nutrient exchange or induced systemic resistance, whereas entry of pathogens into plant internal tissues can be detrimental (Compant et al., 2021). The root endosphere therefore has additional controls such as mechanical barriers and the plant immune system. Consistent with this, PERMANOVA indicated significant differences between rhizosphere and endosphere communities, with compartment explaining a larger fraction of variation for bacteria (R^2^=0.44) than for fungi (R^2^=0.11). Possible explanations for the stronger compartmentalization of bacteria compared to fungi could be fungal hyphae spanning the root–soil interface and connecting fungal populations across compartments, higher sensitivity of bacteria to root barriers or the plant immune system, or a higher abundance of generalists in the fungal community. Given the distinct environments and community compositions of the two compartment, we hypothesized that the genetic basis of microbiome control would be different between the root endosphere and the rhizosphere. Consistent with this, we did not detect QTLs affecting both root endosphere and rhizosphere microbiome elements, emphasizing the importance of studies specifically researching plant genetic mechanisms for endosphere microbiome control.

In the rhizosphere bacterial community we discovered a pleiotropic locus affecting bacterial community composition, bacterial community diversity, and the relative abundance of several genera. The closest gene to the GWAS peak was a homolog of *AtFTIP3*, which is involved in lateral root formation (Xuan et al., 2024). Lateral root formation alters root architecture and surface area, changing the spatial distribution of exudates and oxygen gradients that attract or deter different microbes (Lacroix et al., 2026; Tantriani et al., 2026). These shifts in habitat and resource availability can reshape microbial community composition and diversity in the rhizosphere (Zhang et al., 2023). An interesting question for future work is what has been the main evolutionary force in generating genetic variation at this candidate gene: do *L. perenne* accessions differ in lateral root formation because this results in different rhizosphere microbiomes (for instance, promoting associations with beneficial microbes or reducing associations with pathogenic microbes), or are altered microbiomes a mere side effect of adaptive differentiation in plant resource acquisition strategies (with lateral root formation as a key driver of, for instance, differences between acquisitive and conservative strategies)? Experiments in which genotypes with contrasting alleles at the pleiotropic locus are grown at different resource availabilities, with and without a live soil microbiome, can provide more insight in this question.

In addition to the homolog of *AtFTIP3* at the pleiotropic locus, our GWAS analysis identified additional candidates for follow-up. For example, in the rhizosphere microbiome GWAS a homolog of *AtOTU2 co-located with a QTL peak for* relative abundance of the pathogenic fungal genus Alternaria. In Arabidopsis, *AtOTU2* encodes a deubiquitinase that protects the cysteine protease *RD21A* from clubroot (*Plasmodiophora brassicae*) effectors, contributing to resistance against this protist pathogen (Li et al., 2025). Possibly, a similar mechanism is involved in resistance against fungal pathogens such as Alternaria. We also found a QTL for the putative grass pathogenic genus *Slopeiomyces* with a homolog of *AtALA1* being the closest gene to the peak SNP. The *AtALA1* gene is involved in vesicle trafficking at the plasma membrane affecting root exudation patterns and resistance to another fungal pathogen *Verticillium dahliae* (Wang et al., 2025). In the endosphere microbiome GWAS we found a QTL for the *Pir4 lineage* relative abundance with the peak SNP inside a homolog of *AtSTP3*, a symporter drawing sugars from the apoplast into the cell (Büttner et al., 2000). STP transporters are implicated in competition for sugars between the host plant and endophytic bacteria (Chen et al., 2023). Furthermore, the *Pir4 lineage* consists of oligotrophic, facultative anaerobes capable of fermenting simple sugars in low oxygen micro-niches present in root internal tissues (Dedysh et al., 2020; Pan et al., 2025). Hence, a mechanism where natural variation in *STP3* affects apoplastic sugar concentrations needed for growth of *Pir4 lineage* bacteria seems credible. We also found a QTL for the endosphere relative abundance of *Mesorhizobium*, a root endophyte genus best known for nodule-associated symbiosis in legumes but also shown to be plant-growth promoting in tomato (Menéndez et al., 2020). The peak SNP was located inside the sequence of a homolog of *AtSVL1*, which encodes a glycosylphosphatidylinositol (GPI)-anchored protein located on the plasma membrane which together with its paralog *AtSHV3* impacts cellulose deposition, cell wall integrity, and root hair phenotypes (Hayashi et al., 2008; Yeats & Somerville, 2016). Possibly, natural variation in *SVL1* impacts cell wall organization in *L. perenne*, affecting the endosphere colonization ability of *Mesorhizobium*. Additionally, we found a QTL for the genus *Niastella*, a common root endosphere genus (Beckers et al., 2017; J. Liu et al., 2023; Sun et al., 2021; J. Wang et al., 2024). This genus mapped nearest a homolog of *AtACO1*, which affects ethylene production in root tips and lateral root development (C. H. Park, 2018). Finally, in the fungal endosphere we observed a QTL for the relative abundance of the pathogenic genus *Drechslera*. Within 700 bp was a homolog of *AtPME11*, a pectin methylesterase. Multiple *PMEs* have been implicated in resistance or susceptibility against necrotrophic fungi (Pecatelli et al., 2026) and a homolog of *PME11* was found upregulated in resistant *Vitis Vinifera* (grapevine) genotypes upon *Botrytis cinerea* infection (Lagrèze et al., 2025).

Together these results advance our understanding of host genetic control over root-associated microbiomes and provide targets for breeding to harness plant–microbe interactions for crop improvement. Plant-associated microbiomes are receiving substantial interest for their potential to increase crop productivity and health (Compant et al., 2025). Genetically homogeneous populations are more vulnerable to disease, a phenomenon known as “the monoculture effect” (King & Lively, 2012). For plants that are frequently cultivated in monoculture systems such as grasses, it is therefore especially important to understand the genetic basis of tolerance to pathogens. Here, we identified several candidate genes for the relative abundance of known pathogenic fungi, including *Slopeiomyces* and *Alternaria*. These candidate genes require validation experiments to verify their effect, which was beyond the scope of the present study. Nevertheless, knowledge of genes potentially related to pathogen-resistance and their underlying mechanisms will be crucial to enhancing the overall resilience and productivity of *L. perenne* and other monoculture crops.

## Author contributions

The study was conceived by PR, KJFV, WHvdP & JK. PR performed the experiment helped by FCH, SEH provided guidance with microbiome analysis and interpretation, ALvE did the data analysis supported by PR & BLS. PR & AlvE wrote the manuscript with help from KJFV, WHvdP, BLS and all co-authors.

## Acknowledgements

ALvE was supported by the Perspectief research program SoilProS with file number P20-45, which is financed by the Dutch Research Council (NWO) and stakeholders. We thank Torben Asp for making the plant material available for this study.

## Data & code availability

Raw sequence reads are deposited in ENA under project number PRJEB130644. All code to generate data files, tables, and figures is available on github (https://github.com/snoeklab/lolium). Supplementary files S1-S6 are available on Zenodo (https://doi.org/10.5281/zenodo.25051063).The 16S ASV table and the ITS OTU table are available in **File S1** and **File S2**. The GWAS output (SNP positions and p-values) is available in **File S3**. All QTLs including peak SNP position and p-value, candidate genes in a 0.1 interval, their closest Arabidopsis thaliana homologs determined by blastx, and the corresponding e-values and bitscores can be found in **File S4**. All detected genes and non-coding RNAs in the genome assembly, their positions, their closest A. thaliana homologs as determined by blastx, and the corresponding e-values and bitscores are available in **File S5**. Benjamini-Hochberg corrected p-values for selected traits can be found in **File S6**.

## Supplementary Figures

**Figure S1:**
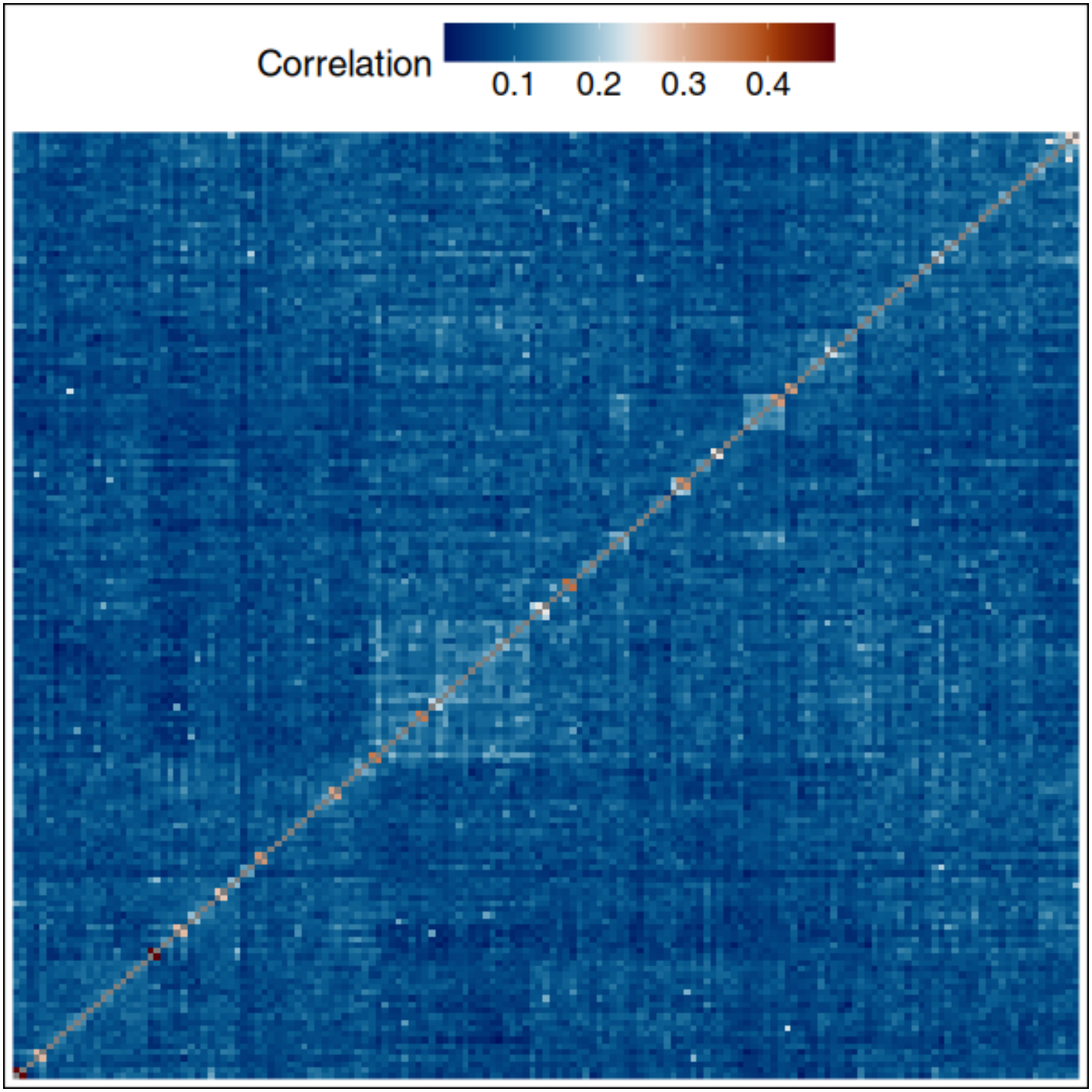
Heatmap of pairwise between-genotype correlations based on SNP profiles of the entire plant population (239 accessions). Rows and columns are ordered using a hierarchical clustering of the correlation matrix.

**Figure S2:**
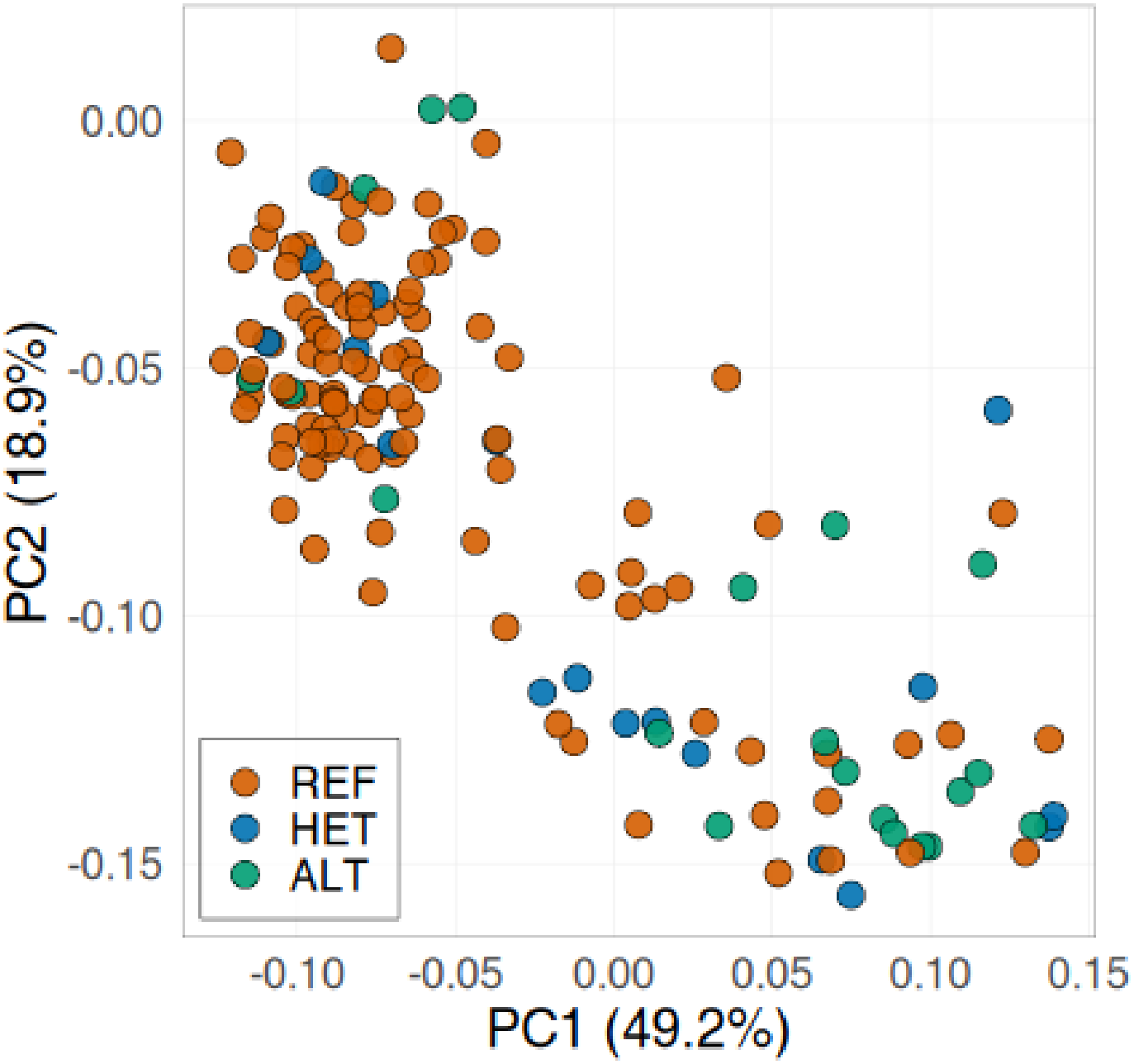
PCoA of bacterial rhizosphere community composition (genus rank) using Bray-Curtis distance. Color shows the genotype of each *L. perenne* accession for the peak SNP of the pleiotropic locus (chr7, 290459937 bp).

